# Modeling Oncogenic *RIT1* Mutations In Vivo Reveals Lung Adenocarcinoma Progression and Distinct Multi-Kinase Inhibitor Vulnerabilities

**DOI:** 10.64898/2026.12.10.772376

**Authors:** Tenzin Passang, Anthony Lima, Amy Yu, Ashley DiMarco, Danilo Maddalo

**Affiliations:** Department of Translational Oncology, Genentech, South San Francisco, CA, USA

## Abstract

RIT1, a small GTPase in the MAPK family, is mutated in roughly 2% of patients with lung adenocarcinoma. These mutations are predominantly found within or adjacent to the highly conserved switch II pocket (SWII) in the G-domain. Amongst them, somatic RIT1 single-nucleotide variant (SNV) resulting in M90V substitution in the switch II domain represent the most frequently mutated allele. Historically, the role of RIT1 in cancer, particularly lung cancer, remained poorly characterized owing to a scarcity of relevant experimental models. Recent studies established a novel murine model of NSCLC harboring RIT1^M90I^, validating its oncogenic ability and profiling potential therapeutic vulnerabilities, including SHP2 and RAS tricomplex inhibitors. These results challenge the traditional classification of RIT1-altered tumors as “oncogene-negative,” opening new avenues for targeted therapeutic strategies in clinical settings. While M90I is a critical finding, it is only one of several clinical variants observed in patients, alongside mutations such as M90V, F82C, and A77S. Similar to M90I, the M90V and F82C variants cluster within the SWII domain, whereas A77S is positioned a single amino acid upstream of the SWII boundary beginning at residue 78. However, the precise *in vivo* oncogenic capacity of these specific clinical RIT1 variants, along with their targeted therapeutic susceptibilities, has yet to be fully elucidated. To evaluate the biological impact of patient-derived RIT1 mutations *in vivo*, we utilized a Somatically Engineered Mouse Model (SEMM) strategy. Intratracheal lentiviral delivery targeted Trp53 inactivation and expression of human RIT1 variants (RIT1^A77S^, RIT1^F82C^, RIT1^M90I^, RIT1^M90V^) or RIT1^WT^ in Rosa26-Cas9 mice. Tumor burden (micro-CT) and survival were monitored, and primary tumor lines were screened against MAPK, PI3K, and cholesterol biosynthesis inhibitors. All mutant variants induced multi-focal LUAD with 100% penetrance with varying latencies, whereas RIT^WT^ caused indolent or no disease (80% survival past 65 weeks). Tumor lines derived from RIT1^Mut^ infected animals showed uniform nanomolar sensitivity to pan-RAS inhibitor RMC-6236, allele-specific sensitivity to belvarafenib and statins. Altogether, the SEMM platform facilitates the rapid generation of *in vivo* models, further enabling the comprehensive interrogation of diverse, infrequent, and clinically relevant genetic alterations, such as RIT1 variants in lung adenocarcinoma.

## Introduction

The small GTPase RIT1 in the MAPK family is a recurrent oncogene mutated in approximately 1%–2% of human lung adenocarcinomas (LUAD) [1]. These mutations predominantly cluster within or adjacent to the highly conserved Switch II motif [2], such as the A77S, F82C, M90I, and M90V alleles (Fig. 1a). Recent landmark studies by DiMarco et al. and Mozzarelli et al. demonstrated that the predominant RIT1^M90I^ allele acts as an actionable oncogenic driver *in vivo*, establishing a critical proof-of-concept for RIT1-driven lung tumorigenesis and baseline sensitivity to MAPK pathway inhibition [3,4]. However, these foundational studies focused exclusively on M90I, leaving the field to treat diverse RIT1 alterations as a functionally uniform entity. Whether distinct clinical variants spanning both frequent alleles (e.g., A77S, M90I) and rarer switch II substitutions (e.g., F82C, M90V) exhibit equivalent *in vivo* oncogenic potency, or whether specific mutations dictate distinct effector interactions and drug vulnerabilities, has not been systematically investigated. Here, we address this gap by performing a comparative *in vivo* and pharmacological dissection across four distinct clinical variants utilizing somatically engineered mouse models (SEMMs [5,6]).

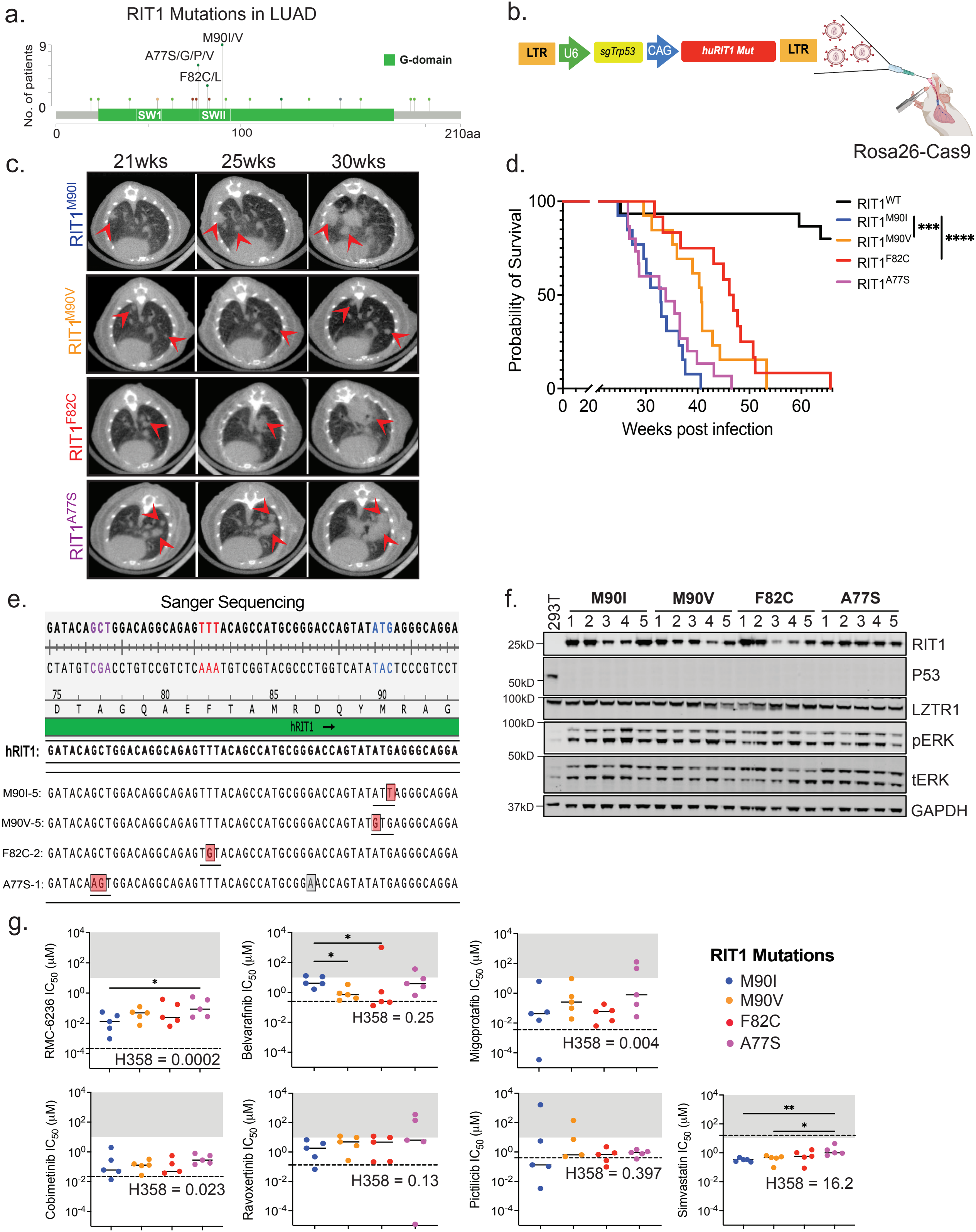
**(a)** Lollipop plot of RIT1 mutations prevalent in human lung adenocarcinoma patients (8109 samples/ 7591 patients) as obtained from cBioPortal database. Missense mutations at Methionine (M) position 90, Aspartate (A) 77 and Phenylalanine (F) 82 identified as frequently mutated residues in patients. **(b)** Schematic showing the generation of the RIT1-mutant SEMMs through intra-tracheal delivery of lentiviral particles containing RIT1 transgene into the lungs of Rosa26-Cas9 mice. **(c)** Left: MicroCT (μCT) lung cross-section images of the RIT1 infected mice at 21, 25, and 30 weeks post infection. Red arrowheads indicate individual tumor lesions. Right: Macroscopic pictures of whole lungs from moribund RIT1 mice upon necropsy. **(d)** Kaplan-Mier plot showing survival of RIT1-mutant mice. RIT^WT^ (n=15), RIT^M90I^ (n=13), RIT^M90V^ (n=13), RIT^F82C^ (n=12), RIT^A77S^ (n=15). **(e)** Representative traces from Sanger sequencing of human RIT1 gene validating M90I, M90V, F82C, A77S mutations in RIT1 cell lines. **(f)** Western blot analysis of P53 and RIT1, LZTR1, phosphorylated ERK (pERK) and total ERK (tERK) in RIT1 mutant cell lines at baseline. HEK293T used as a control cell line. **(g)** CellTiter-Glo assay showing dose response of RIT1 mutant lines to a panel of small molecule inhibitors identified in DiMarco et al. Summary of IC50 values for individual cell lines with the median IC50 value for each RIT1 mutation shown. Dotted black lines indicate IC50 values for the NCI-H358 cell line. Assay cutoff sensitivity at 10 μM is shown as a gray shaded area. For panel d, the Logrank (Mantel-Cox) test was adopted for survival analysis. For panel g, non-parametric Kruskal-Wallis multiple comparisons test was used to compare IC50 between mutants. *p<0.05, **p<0.01, *** p<0.001, ****p<0.0001

## Materials and Methods

### Animal studies

Animals were maintained in accordance with the Guide for the Care and Use of Laboratory Animals (National Research Council 2011). Genentech is an Association for Assessment and Accreditation of Laboratory Animal Care International–accredited facility, and all animal activities in this research study were conducted under protocols approved by the Genentech Institutional Animal Care and Use Committee. Mice were housed in individually ventilated cages within animal rooms maintained on a 14:10-hour light/dark cycle. Animal rooms were temperature- and humidity-controlled, between 68ÅãF and 79ÅãF (20.0ÅãC and 26.1ÅãC) and 30% and 70%, respectively, with 10 to 15 room air exchanges per hour. Rosa26.Cas9.HTN.ki.B6N.4B3-1 (Cas9) mice were generated and maintained at Genentech. Heterozygous and homozygous knock-in Cas9 mice of both sexes were used. The RIT1^Mutant^/Trp53KO (RIT1^mut^) somatically engineered mouse model (SEMM) was generated by intratracheal instillation of Cas9 mice with 60 μL of LentiRIT1 virus diluted in minimum essential medium. LentiRIT1 (pLenti-U6>sgTrp53-CAG>{hRIT1[NM_006912.6](M90I)}), (pLenti-U6>sgTrp53-CAG>{hRIT1 [NM_006912.6] (M90V)}), (pLenti-U6>sgTrp53-CAG>{hRIT1[NM_006912.6] (A77S)}), (pLenti-U6>sgTrp53-CAG>{hRIT1[NM_006912.6] (F82C)}), (pLenti-U6>sgTrp53-CAG>{hRIT1[NM_006912.6]}) were generated by VectorBuilder. The Trp53 sgRNA sequence is AGGAGCTCCTGACACTCGG. Each mouse was infected with 2.26 × 107 Transduction units (TU) of lentivirus to assess tumor formation and survival up to 2 years. A total of 14 to 18 mice were enrolled per group. Micro-CT imaging was performed starting 21 weeks post infection, and tumor burden was calculated as in (3).

Mice were excluded from the survival study if they died during infection or were euthanized due to non-tumor related symptoms such as fighting wounds, skin or eye problems.

### In vitro CellTiter-Glo Assay

NCI-H358 (RRID:CVCL_1559) were obtained from ATCC and Lenti-X™ 293T Cell Line from Takara via the Genentech core lab. RIT1Mut and NCIH358 lines were cultured in RPMI, 10% Tet-free heat-inactivated FBS (Sigma), 1% Lalanyl-L-glutamine (Gibco), and 1% penicillin/streptomycin (Gibco) and were maintained at 37 C in 5% CO2. Lenti-X™ 293T were cultured in DMEM, 10% Tet-free heat inactivated FBS (Sigma), 1% L-alanyl-L-glutamine (Gibco), and 1% penicillin/streptomycin (Gibco) and were maintained at 37ÅãC in 5% CO2.Cell viability assays were performed using CellTiter-Glo (Promega) according to the manufacturer’s instructions. Cells were seeded on ultralow adhesion Corning spheroid 96-well plates on day 0 at 3,000 cells per well. Experimental compounds (belvarafinib, cobimetinib, migoprotafib, ravoxertinib, pictilicib, simvastatin, lovastatin) were synthesized by Genentech and dissolved in DMSO. RMC-6236 was purchased from MedChemExpress and dissolved in DMSO. Compound treatments were titrated from 10 μM highest concentration to 2.6X10-5 μM, and were added on day 1. Viability measurements were taken on day 7 using the EnVision 2105 multimode plate reader (PerkinElmer). Asymmetric Sigmoidal Five-Parameter Logistic model was used to generate dose response curves to enumerate half-maximal inhibitory concentrations (IC50) on Prism software.

### Western Blot

For Western blotting of murine RIT1-Mut cell lines and 293T, cells were seeded on flatbottom six-well plates (Corning) at 500,000 cells per well. Cells were harvested and lysed in RIPA buffer and 1Å∼ Halt Protease Inhibitor Cocktail (Thermo Fisher Scientific) and 1x Phosphatase Inhibitors (Thermo Fisher Scientific) on ice for 10 minutes and were vortexed every 5 minutes. Supernatants containing protein were obtained by centrifugation at max speed at 4ÅãC, and the total protein concentration was quantified via a Pierce bicinchoninic acid (BCA) assay (Thermo Fisher Scientific). Bolt Sample Buffer and reducing agent (Invitrogen) were added, and protein samples were denatured at 70ÅãC for 10 minutes. 30 micrograms of protein was loaded and run on 4% to 12% Bolt Bis-Tris Plus gels at 200 V for 32 minutes. Gels were transferred using iBlot 2 (Thermo Fisher Scientific) onto nitrocellulose membranes. Membranes were washed in TBS-Tween 20 and incubated in blocking buffer (Intercept) for 1 hour and then with primary antibodies overnight at 4ÅãC. Antibodies used are as follows: pERK1/2 (Thr202/Tyr204; Cell Signaling Technology, 4370), 1:1,000; total ERK (Cell Signaling Technology, 9107), 1:1000; RIT1 (Abcam, ab53720), 1:1,000; GAPDH (Cell Signaling Technology, 2118), 1:2,000; GAPDH (Proteintech, 60004-1), 1:10,000; and p53 (Cell Signaling Technology, 2524), 1:500. Membranes were washed and incubated with secondary antibodies (LI-COR Biosciences) at 1:15,000 for 1 hour at room temperature. Membranes were washed and imaged using a LI-COR Odyssey IR imaging system and analyzed in Image Studio Lite software (LI-COR Biosciences).

### Sanger Sequencing

Genomic DNA from tumor cell lines was isolated using the DNeasy kit (QIAGEN) and sonicated for 20 seconds. For RIT1 sequencing, PCR was performed using 1X PrimeSTAR Max Premix (Takara Bio) with forward primer 5′-CCCAGCTTTCTTGTACAAAGTGG and reverse primer 5’-CAGCAACCAGGATTTATACAAGGAGGAG. PCR products were Sanger-sequenced and aligned using SnapGene (RRID:SCR_015052) or multiple sequence alignment.

### Statistical analysis

All statistical analysis was done on Prism software. For IC50 comparison across RIT1 mutant lines, non-parametric Kruskal-Wallis multiple comparisons test was used. The Logrank

(Mantel-Cox) test was adopted for survival analysis.

## Results

In order to systematically compare the in vivo oncogenic potential of RIT1 mutants in the lung epithelium, Rosa26-Cas9 transgenic mice were infected by intra-tracheal delivery with 2.26 × 10^7^ Transduction units (TU) of lentivirus expressing a single-guide RNA targeting Trp53 (sgTrp53) alongside a human RIT1 mutant (Lenti-RIT1^Mut^) transgene as previously shown [3]. Vector containing human RIT1 wild type (Lenti-RIT1^WT^) transgene was used as control (Fig. 1b). Micro-CT scan analysis showed tumor formation in all animals infected with RIT1 mutants with clear tumor progression 21 weeks post infection (Fig. 1c, Suppl. Fig. 1a). Terminal necropsies confirmed the formation of multi-focal lung tumors in the RIT1 mutants. On the contrary, only 4 out of 15 animals infected with RIT1^WT^ developed tumors, of which only 1 was aggressive and 3 indolent tumors (Suppl. Fig. 1a, Suppl. Movies 1 & 2). Consistent with the incomplete penetrance, the majority of RIT1^WT^ infected mice (80%) lived over 65 weeks (Fig. 1d). 2/15 infected with RIT1^WT^ died at around 60 weeks of unknown reasons with no evidence of lung tumors. In the RIT1^Mut^ infected groups, all animals died due to tumor related symptoms by 64 weeks. Symptoms include dyspnea, severe lethargy, ataxia and weight loss. Overall survival for animals infected with RIT1 M90I was similar to A77S with a median survival of 33 weeks, while animals infected with RIT1 F82C and M90V had a prolonged latency with a median survival of 40-46 weeks (Fig. 1d). Established lung tumors from RIT1 mutant infected mice were harvested to generate cell lines to evaluate their characteristics *in vitro*. Sanger sequencing verified successful genomic integration and expression of the distinct human variants in the cell lines established from tumors, confirming the correct nucleotide substitutions across the engineering groups (Fig. 1e). Immunoblotting on lysates of cell lines also confirmed robust and stable protein expression of the exogenous human RIT1 variants (∼25 kDa) as well as loss of p53 (Fig. 1f) compared to the HEK-293T control cells. No variation in the levels of the protein LZTR1, known to regulate RIT1 degradation [7], was observed. Increased levels of ERK phosphorylation were observed across RIT1 mutants compared to the control, confirming MAPK pathway activation. To uncover therapeutic vulnerabilities associated with *RIT1*-driven LUAD, RIT1 cell lines were tested for sensitivity to a wide range of inhibitors of the MAPK and the PI3K pathway (Fig. 1g). We utilized the human *KRAS*-mutant LUAD cell line H358 as a reference baseline for comparative half-maximal inhibitory concentrations (IC50) (Suppl. Fig 1b). Most RIT1 tumor lines showed uniform 2-digit nanomolar range sensitivity to the pan-RAS inhibitor, daraxonrasib, suggesting interdependence between RIT1 and KRAS. While heterogeneity in drug response was noted among RIT1 lines harboring the same mutation, the median IC50 for daraxonrasib only differed between M90I (0.01 µM) and A77S (0.09 µM) cell lines, while did not differ significantly among other lines. Intriguingly, when treated with the RAF inhibitor, belvarafenib, RIT1 mutants M90V (IC50_median_ = 0.70 µM) and F82C (IC50_median_ = 0.24 µM) showed significant increase in sensitivity when compared to M90I (IC50_median_ = 4.10 µM). A trend similar to M90I was observed with A77S lines (IC50_median_ = 3.84 µM), further suggesting RIT1:RAF engagement may vary across mutants. On the other hand, HEK-293T showed no effect on viability with daraxonrasib and belvarafinib at concentrations as high as 10 µM (Suppl. Fig 1b). No major differences in sensitivity to other MAPK pathway inhibitors (i) such as migoprotafib (SHP2i), cobimetinib (MEKi), ravoxertinib (ERK1/2i) were seen among the mutants. The median IC50 of a pan-inhibitor of class I PI3K, pictilicib, also did not vary across the mutants. On the contrary, RIT1 mutant M90I and M90V lines have significantly lower IC50_median_ (0.34 µM, 0.47 respectively) for HMG-CoA reductase inhibitor, simvastatin, versus A77S lines (1.00 µM). Similar results were found with another HMG-CoA reductase inhibitor, lovastatin (Suppl. Fig. 1c).

## Discussion

The rapid development of a somatically engineered mouse model across four clinical RIT1 alleles confirmed the oncogenic potential of several RIT1 mutations, mirroring the human disease where over 70% of RIT1-mutant lung adenocarcinomas harbor co-occurring TP53 alterations [8]. In addition, RIT1-Mut SEMMs have also showed heterogeneity in tumor latency *in vivo*, indicating that each mutation may have a slightly different behavior. In accordance with this observation, while pan-RAS dependency is universally conserved, individual variants display allele-specific differences in RAF inhibitor and statin sensitivity suggesting that downstream signaling engagement may vary across mutants. The reduced tumor development observed with wild-type RIT1 compared to mutant RIT1 indicates that wild-type overexpression alone is insufficient to achieve full tumorigenic penetrance *in vivo*, consistent with wild-type protein remaining subject to LZTR1-mediated proteasomal degradation. Notably, while evasion of LZTR1-mediated proteasomal degradation and subsequent protein accumulation is well-established as a primary driver of RIT1 switch II mutant oncogenicity [7], the extent to which distinct clinical variants engage additional, allele-specific oncogenic mechanisms including altered intrinsic GTPase kinetics [9] non-canonical membrane dynamics, and cooperation with the Hippo/YAP pathway [8] remains to be fully elucidated. Moreover, future genetic validation using RNAi or CRISPR knockout systems will be essential to definitively confirm that these drug-response profiles are strictly variant-autonomous. Nevertheless, our current work supports that clinical RIT1 variants are not biologically or therapeutically monolithic, establishing a strong foundation for mutant-selective therapeutic development and informed clinical decision-making in RIT1-altered lung adenocarcinoma.

## References

1 Harada G, Yang S-R, Cocco E, Drilon A. Rare molecular subtypes of lung cancer. Nat Rev Clin Oncol. 2023;20(4):229–249.

2 Berger AH, Imielinski M, Duke F, Wala J, Kaplan N, Shi G-X, et al. Oncogenic RIT1 mutations in lung adenocarcinoma. Oncogene. 2014;33(35):4418–4423.

3 DiMarco AV, Ravichandran M, Lau J, Lima A, Lacap J, Larrocha PS-L, et al. RIT1M90I Is a Driver of Lung Adenocarcinoma Tumorigenesis and Resistance to Targeted Therapy. Cancer Res. 2025;85(17):3207–3218.

4 Mozzarelli AM, Cuevas-Navarro A, Shuldiner EG, Vega M, Chatila WK, Xu J, et al. RIT1 Drives Oncogenic Transformation and is an Actionable Target in Lung Adenocarcinoma. Cancer Res. 2025;85(17):3196–3206.

5 Lima A, Maddalo D. SEMMs: Somatically Engineered Mouse Models. A New Tool for In Vivo Disease Modeling for Basic and Translational Research. Front Oncol. 2021;11:667189.

6 Chen H, Durinck S, Patel H, Foreman O, Mesh K, Eastham J, et al. Population-wide gene disruption in the murine lung epithelium via AAV-mediated delivery of CRISPR-Cas9 components. Mol Ther - Methods Clin Dev. 2022;27:431–449.

7 Castel P, Cheng A, Cuevas-Navarro A, Everman DB, Papageorge AG, Simanshu DK, et al. RIT1 oncoproteins escape LZTR1-mediated proteolysis. Science. 2019;363(6432):1226–1230.

8 Rominger MC, O’Brien S, Gupta S, Moorthi S, McSharry M, Kamlapurkar S, et al. Mutant RIT1 cooperates with YAP to drive an EMT-like lung cancer state. Cell Rep. 2025;44(10):116185.

9 Fang Z, Marshall CB, Yin JC, Mazhab-Jafari MT, Gasmi-Seabrook GMC, Smith MJ, et al. Biochemical Classification of Disease-associated Mutants of RAS-like Protein Expressed in Many Tissues (RIT1)*. J Biol Chem. 2016;291(30):15641–15652.

