## Supplementary figures and images for "Modeling Oncogenic *RIT1* Mutations In Vivo Reveals Lung Adenocarcinoma Progression and Distinct Multi-Kinase Inhibitor Vulnerabilities"

### Supplementary Figure 1

#### Supplementary Figure 1

a.

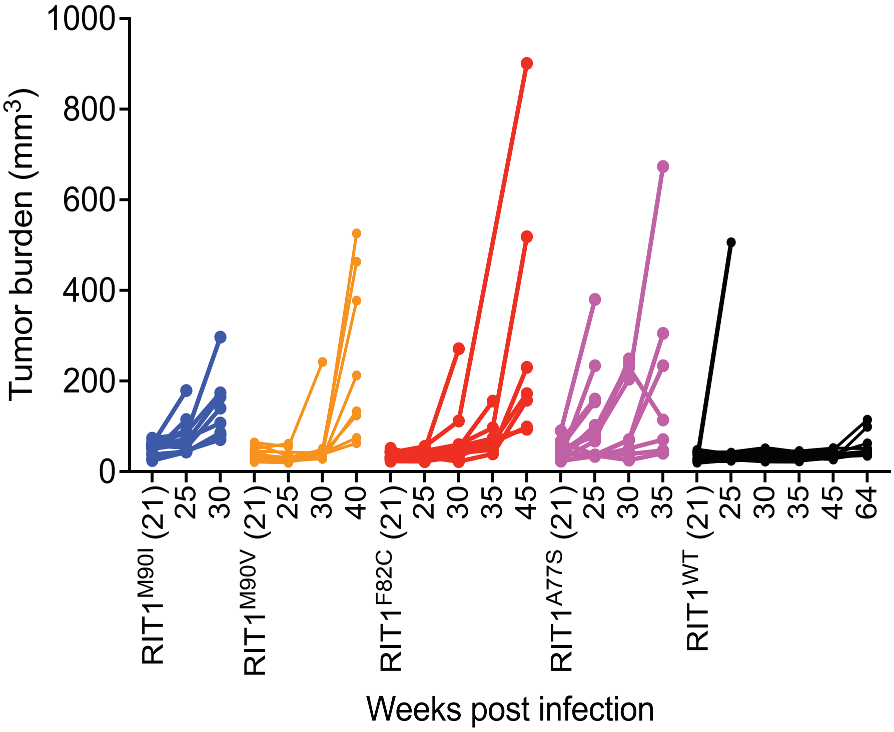



b.

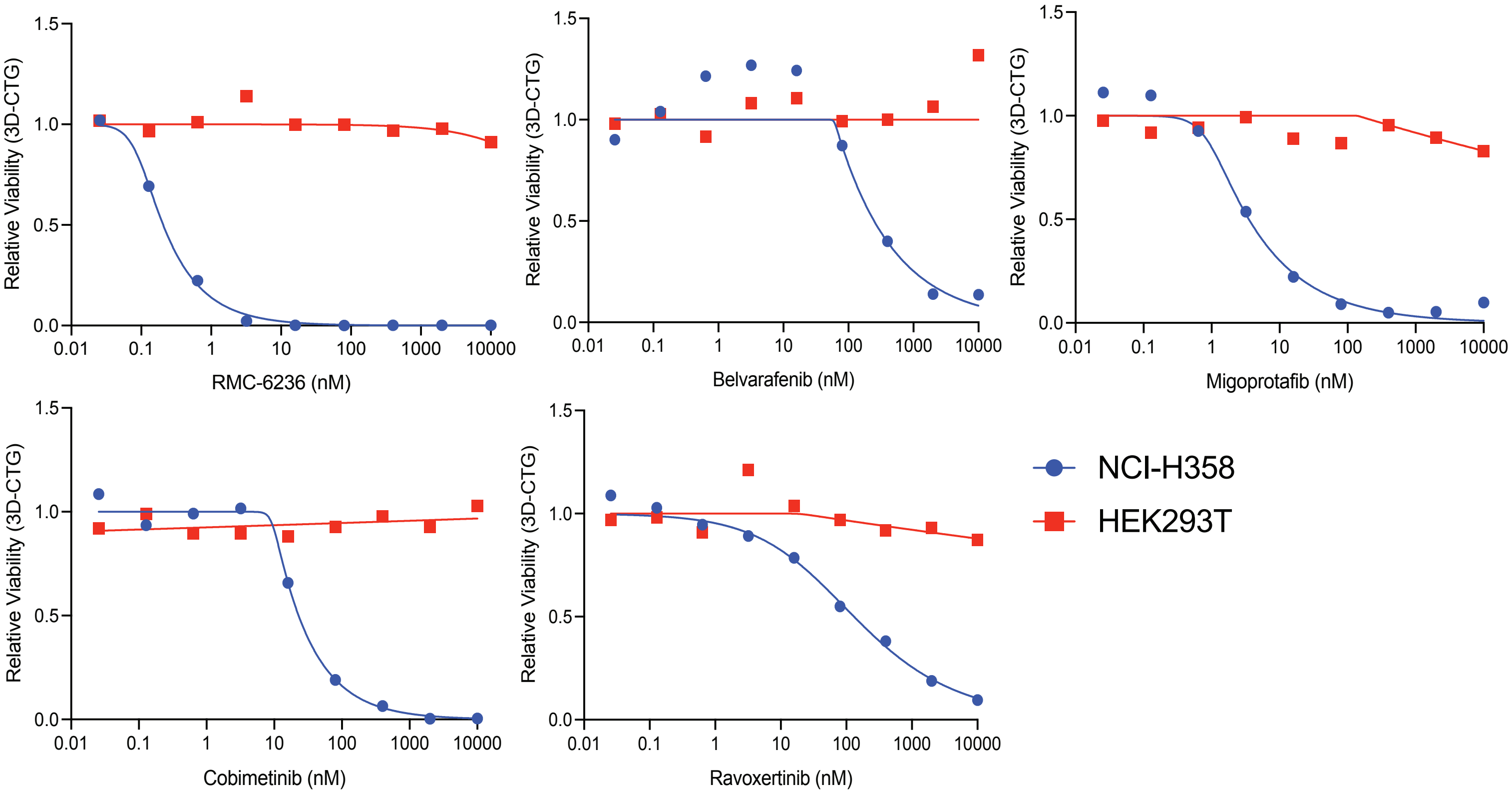



c.

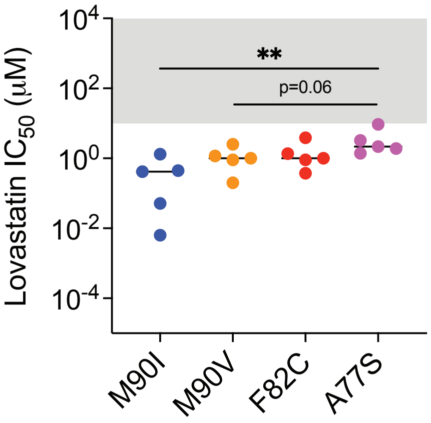
